# Neural representations of binaural processing covary with speech-in-noise performance across the ecological range of interaural time differences

**DOI:** 10.64898/2026.12.06.771736

**Authors:** Jaime A. Undurraga, Jeremie Lienart, Lindsey Van Yper, Pavel Prado, Matías Zañartu, David McAlpine

## Abstract

Interaural time differences (ITDs) are fundamental binaural cues that support spatial hearing and improve speech perception in noisy environments. Although cortical responses to binaural cues can be measured non-invasively, it remains unclear how these responses scale across the ecological range of human ITDs and how they relate to the perceptual benefits of binaural hearing for speech understanding. Here, we combined electroencephalography (EEG) and behavioural measures to investigate the neural and perceptual representations of ITDs in young adults with normal hearing. Cortical sensitivity to ITD was quantified using the interaural time difference following response (ITD-FR), a steady-state response elicited by periodic changes in ITD. ITD-FRs and speech reception thresholds (SRTs) were measured for fixed ITDs spanning the ecological range of human hearing (0-800 µs left ear leading), together with an antiphasic condition designed to produce maximal binaural unmasking. ITD-FR magnitude increased monotonically with ITD, providing a graded neural representation of ITD, whilst simultaneously recorded auditory steady-state responses (ASSRs) revealed little dependence on ITD. Behavioural performance closely matched the neural responses across conditions, with larger ITD-FRs associated with greater improvements in speech-in-noise perception. Across ITD conditions, ITD-FR global field power covaried strongly with SRTs, both in group averages and within participants. Further, a model of cortical activity constrained by the range of ITDs explicitly represented by neurons in the mammalian brain (the *π*-limit) accurately predicted the growth of EEG responses across ecological ITDs, despite being derived from an independent dataset using magnetoencephalography and not being fitted to the present data. Model-derived estimates of cortical population activity also closely matched behavioural speech-in-noise performance, suggesting that a common neural-coding framework links cortical representations of auditory space to binaural listening benefits.

## 1 Introduction

Humans possess a remarkable ability to communicate in complex acoustic environments with many competing talkers, a challenge often referred to as the cocktail-party problem (Cherry, 1953); normal-hearing (NH) listeners can usually understand speech at negative signal-to-noise ratios (SNRs), where the target speech is less intense than the background noise (Plomp, 1977; Miller, 1947). Making sense of complex acoustic environments relies on organising acoustic information into perceptually meaningful sound objects, a process referred to as auditory scene analysis, or ASA (Bregman, 1990). ASA is likely supported by neural processing that emerges along the auditory pathway, transforming spectral and temporal information encoded in the cochlea and auditory nerve into higher-order representations that facilitate sound segregation, sound-source localisation, and, in humans, speech understanding (Vouloumanos et al., 2001; Shinn-Cunningham, 2008; Zatorre et al., 2004; Bizley and Cohen, 2013).

A critical component of ASA is the representation of auditory spatial information. The location of sound sources is conveyed through differences in the sounds arriving at the two ears, namely interaural time and level differences (ITDs and ILDs, respectively), which, together with spectral cues arising from the interaction of sound energy with the head and pinnae, generate a percept of auditory space, including the location of individual sources of sound (Grothe et al., 2010). ITDs are the dominant localisation cue in humans and are particularly important for low-frequency sounds, where exquisite neural processing of temporal fine structure (TFS) supports ITD-discrimination thresholds of just a few tens of microseconds (Garner, 1951; Zwislocki and Feldman, 1956; Klumpp and Eady, 1956; Brughera et al., 2013). Such precision highlights the importance of temporal coding mechanisms in binaural hearing and has motivated extensive investigation of ITD processing throughout the auditory pathway, particularly because of its important contribution to speech understanding in noisy environments. Spatial cues play a critical role in separating competing sound sources (Swaminathan et al., 2016; Xu et al., 2017); listeners experience substantial improvements in speech understanding when competing talkers are spatially separated, a phenomenon referred to as spatial release from masking (Licklider, 1948; Bronkhorst, 2000; Brungart and Simpson, 2007; Bronkhorst, 2015). Consistent with this, binaural disparities can generate large improvements in detection and intelligibility; thresholds for detecting simple signals (pure tones) embedded in noise improve by up to 15 dB when the TFS of signals presented to the two ears differs in phase by 180°, whilst, under more ecologically relevant listening conditions, speech-in-noise understanding improves by up to 8 dB (Hirsh, 1948; Durlach, 1963; Culling et al., 2004; Ewert et al., 2017).

Beyond their perceptual importance, binaural measures are increasingly viewed as markers of suprathreshold auditory processing *per se*. Animal models suggest that noise exposure damages synaptic connections between inner hair cells and auditory-nerve fibres (Kujawa and Liberman, 2015; Furman et al., 2013; Bharadwaj et al., 2019) and impairs auditory-nerve myelination (Wan and Corfas, 2017). These pathologies likely degrade neural synchrony and reduce the fidelity with which temporal information is encoded, even when hearing thresholds are preserved. Because binaural processing depends on the precision of temporal information conveyed by TFS in the two ears and on its subsequent integration by specialised neurons in the brainstem, perturbations in the neural processing of TFS information are predicted to have particularly strong effects on binaural hearing (Bharadwaj et al., 2015; Bernstein and Trahiotis, 2016). Consistent with this view, behavioural sensitivity to ITDs declines with age and is frequently impaired in listeners with hearing loss (Moore et al., 1991; Babkoff et al., 2002; Füllgrabe et al., 2015; Füllgrabe et al., 2018; Vercammen et al., 2018; Best et al., 2022; Sammeth et al., 2025). Similar deficits have been reported using neurophysiological measures of binaural processing (Koerner et al., 2020; Vercammen et al., 2018; Ross, 2018; Papesh et al., 2017; Tolnai et al., 2024).

Due to its critical role in parsing complex acoustic scenes, interest in developing objective neurophysiological measures of binaural processing has increased in recent years. Most existing paradigms employ stimuli in which interaural phase differences (IPDs) are imposed on either the temporal fine structure or the envelope of a carrier signal (Dietz et al., 2013; Salminen et al., 2015; Haywood et al., 2015; Undurraga et al., 2016; Koerner et al., 2020; Vercammen et al., 2018; Vercammen et al., 2017; Ross, 2018; Ross et al., 2007; Ross, 2008; Papesh et al., 2017; So and Smith, 2020), or they employ modulations in interaural coherence (Dajani and Picton, 2006; Chait et al., 2005; Chait et al., 2007; Salminen et al., 2018; Lertpoompunya et al., 2022; Luke et al., 2022). More recently, periodic changes in ITD have been shown to evoke a robust cortical steady-state response, referred to as the interaural time difference following response (ITD-FR), which provides an objective measure of cortical sensitivity to ITD (Undurraga et al., 2024).

Although these studies demonstrate robust cortical sensitivity to binaural cues and provide important insights into the neural representation of auditory spatial cues, it remains unknown how cortical responses to ITDs scale across the ecological range of ITDs encountered during natural listening, i.e., the range generated by the separation of the ears due to the size of the head. Most studies of binaural hearing focus on threshold-level sensitivity to supra-ecological ITDs; specifically, to frequency-dependent ITDs in the form of IPDs in which spectral components in a sound are shifted by a constant phase across the ears rather than by a constant time (as would be the case for most natural sources).

Although phase-inverted signals (or maskers) provide for maximum listening performance—threshold detection of tones or speech understanding, for example—the extent to which objective measures of binaural processing are adapted to the range of ITDs commonly experienced under natural listening conditions remains to be determined, and the relationship between neural measures of sensitivity to ITD and perceptual benefits that accrue from binaural hearing—particularly for speech-in-noise understanding—remains poorly understood. Establishing such a relationship would be informative about the neural mechanisms supporting spatial hearing, facilitating the development of objective biomarkers of functional binaural performance.

Here, we combined electroencephalography (EEG) and behavioural measurements of speech perception in noise to investigate the neural and behavioural representations of ITDs across the ecological range of human hearing. Specifically, we hypothesised that cortical responses would scale across the ecological range of ITDs and that this neural representation would predict the perceptual benefits of binaural hearing for speech understanding in noise. To assess this, we measured ITD-FRs and speech reception thresholds (SRTs) at ITDs of 0, 100, 200, 400, and 800 µs—ITDs constrained to the ecological range generated by the size of the human head—as well as in a condition designed to produce maximal binaural unmasking through an interaural phase inversion of the target speech. The data demonstrate that cortical responses scale systematically with ITD and covary with the perceptual benefits of binaural hearing, both in group averages and within participants. However, phase-inverted speech signals provided the best speech understanding in noise, and phase-inverted transitions in amplitude-modulated (AM) noise elicited the largest cortical responses.

Then, using a cortical population-coding model developed from an independent dataset—magnetoencephalography (MEG) measurements of human binaural processing and single-neuron recordings from macaque auditory cortex (Undurraga et al., 2024)—we found that the model accounted for both the observed EEG responses and behavioural performance, and did so without additional fitting to the EEG data. Specifically, the model accurately reproduced the increase in cortical activity observed in EEG recordings as well as the improvements in behavioural SRTs. This generalisation suggests a common framework linking cortical representations of auditory spatial cues to behaviourally relevant tasks such as speech understanding in background noise and supports the development of objective measures of human listening performance.

## 2 Methods

### 2.1. Participants

Twenty-three adults participated in the study (10 females; mean age = 25.4 years, SD = 5.0 years, range = 18-35 years). Both electrophysiological and behavioural measurements were obtained from all participants.

Participants underwent a comprehensive hearing assessment that included otoscopy, 226-Hz tympanometry, pure-tone audiometry (PTA), and distortion-product otoacoustic emissions (DPOAEs). Air-conduction thresholds were obtained using the modified Hughson-Westlake procedure at octave frequencies from 250 to 8000 Hz, with an additional measurement at 6 kHz (AC440 audiometer, Interacoustics, Middelfart, Denmark). All participants exhibited thresholds of 20 dB hearing level (HL) or better between 250 and 4000 Hz, except for one listener who had a threshold of 25 dB HL at 2000 Hz in the left ear (Figure 1). This participant was retained in all analyses. Interaural threshold asymmetries did not exceed 10 dB between 250 and 4000 Hz, except for one participant who exhibited a 15 dB asymmetry at 4 kHz.

**Figure 1.**
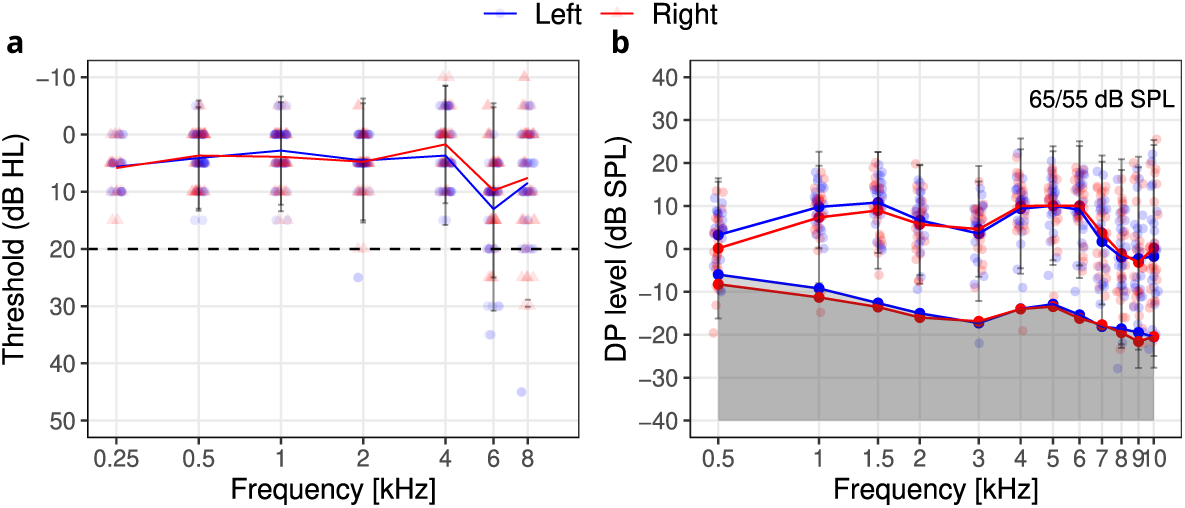
**a** Pure-tone audiograms and **b** distortion-product otoacoustic emissions for all participants. The level of background noise is shown by the grey shaded areas in **b**. The ear is indicated by colour, with blue representing the left and red representing the right ear. Individual responses are shown by each point whilst the mean and the standard deviation are indicated by the solid lines and the error bars, respectively.

DPOAEs were recorded using an Interacoustics Titan system (Middelfart, Denmark) at 12 frequencies between 500 and 10 000 Hz, with an f2/f1 ratio of 1.22 and primary levels of 65/55 dB sound pressure level (SPL). Participants were not excluded based on DPOAE measurements.

The study was approved by the Macquarie University Human Research Ethics Committee (reference number 52020527017402). All participants provided written informed consent prior to participation and received financial compensation for their time.

### 2.2. Stimuli

The EEG stimuli consisted of bandpass-filtered white noise that was sinusoidally amplitude-modulated. The lower cutoff frequency was fixed at 100 Hz, whereas the upper cutoff frequency varied according to the experimental condition. Broadband noise was selected because it supports robust lateralisation across a wide range of ITDs and allows comparison with natural broadband signals such as speech (Trahiotis and Bernstein, 1986; Stern et al., 1988; Trahiotis and Stern, 1989; Stern and Trahiotis, 1992; Yost et al., 2007).

ITDs were manipulated such that the stimulus alternated periodically between a diotic condition (0 µs ITD) and a fixed non-zero ITD. These periodic changes are referred to as interaural time modulations (ITMs), and the corresponding steady-state neural response is referred to as the ITD-FR (Undurraga et al., 2024). ITD transitions were introduced at the minima of the AM cycles to minimise transient artefacts associated with abrupt binaural changes (Figure 2a-f). Simultaneously, the AM elicited auditory steady-state responses (ASSRs), which served as a control neural measure. ITMs were presented at a rate of 6.74 Hz, a frequency previously shown to evoke robust steady-state binaural responses (Haywood et al., 2015; Undurraga et al., 2016; Vercammen et al., 2018; Koerner et al., 2020; So and Smith, 2020; Undurraga et al., 2024). Note that the ITM rate represents the total number of ITD transitions per second, including transitions both to and from the non-zero ITD.

**Figure 2.**
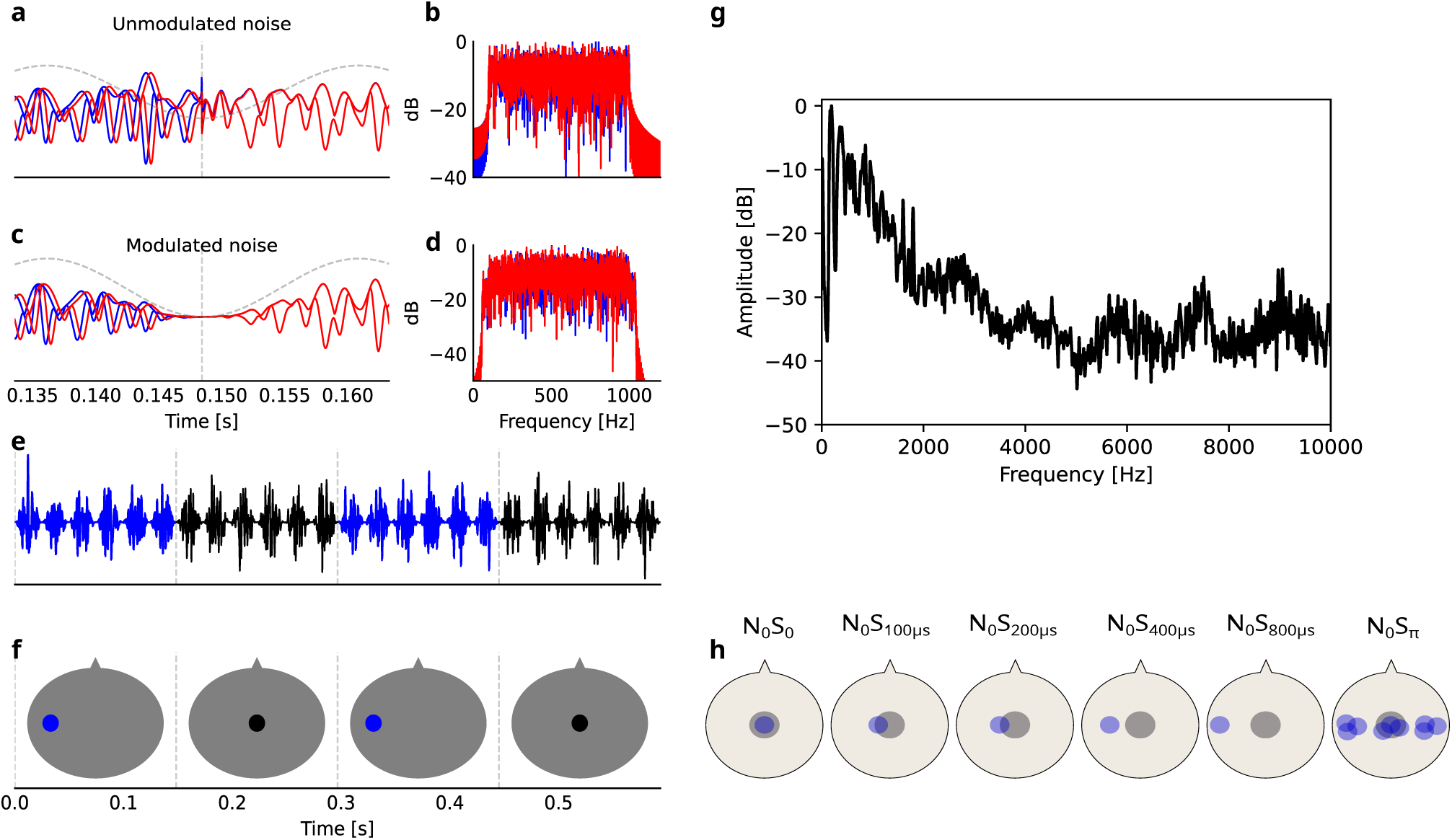
Time- and frequency-domain illustration of the stimuli. **a** and **b** show the time- and frequency-domain waveforms of the unmodulated band-passed noise, whilst **c** and **d** show the waveforms of the modulated stimulus. Both the TFS and envelope (obtained via the Hilbert transform) are shown in the time domain alongside the AM (grey dashed line). The colours indicate the signals presented to the left (blue) and right (red) ears. The timing of an ITM is shown by the grey vertical dotted lines. Note that ITD transitions create artefacts observed in the envelope of the unmodulated signal (**a**) as a sharp transient at the time of the transition introducing energy within and outside the frequency range of the noise (below 100 Hz and above 1000 Hz; panel **b**). Introducing the AM (**c**) completely eliminates these artefacts (panel **d**). **e** shows a zoomed-out version of **c** with blue colour indicating a left-ear-leading ITD and black colour indicating a diotic (no ITD) stimulation. The intracranial sound images of these ITMs are shown in **f**. **g**, Average spectral amplitude (in dB) of the masking noise obtained by averaging the ten digits used in the behavioural SRT test. **h**, Illustration of ITDs used in the behavioural SRT test. The ‘sound image’ conveying the speech is illustrated by the blue circles whilst the diotic noise is illustrated by the grey circles. Note that lateralisation of the sound image increases with increasing ITD.

All EEG stimuli were presented continuously for approximately 6 min per condition (87 epochs of 4.156 s) at 65 dB SPL, with conditions presented in random order across participants.

Stimuli were generated using the open-source “AEP-GUI” platform and delivered through an RME Fireface UC sound card (24-bit, 48-kHz sampling rate) connected to electromagnetically shielded ER-2 insert earphones (Etymotic Research). Output levels were verified using a Brüel & Kjær 2-cc coupler.

### 2.3. EEG recordings

EEG recordings were obtained using a BioSemi ActiveTwo system (Amsterdam, the Netherlands). Sixty-four electrodes were positioned according to the international 10-20 system, with additional electrodes placed on the left and right mastoids (LM and RM). Eye movements were monitored using electrodes placed at the right infra-orbital and right lateral canthus locations.

Data were acquired at a sampling rate of 16 384 Hz and a resolution of 24 bits/sample (31 nV least significant bit). Voltage offsets were maintained below 40 mV. The recording system employed a fifth-order sinc low-pass response with a cutoff frequency of 3334 Hz.

Real-time frequency monitoring was performed using the open-source Python toolbox “Biosemi Real-time”. During data collection, participants were seated in an acoustically and electromagnetically shielded sound booth and watched a subtitled film of their choice whilst remaining as relaxed and still as possible. Recording sessions lasted approximately one hour.

### 2.4. EEG preprocessing and response extraction

Offline analyses were performed using the open-source Python package “pEEGy” (Undurraga, 2026). Data were first referenced to Cz and inverted in polarity. Recordings were subsequently downsampled to 1024 Hz, and electrodes exhibiting consistently poor contact quality were automatically identified and excluded from further analysis.

Eye-blink artefacts were removed using an iterative template-matching algorithm (Valderrama et al., 2018). Data were then filtered between 2 and 90 Hz for spectral analyses and between 2 and 8 Hz for time-domain averaging. Filtering was performed using finite impulse response (FIR) Kaiser filters with a stopband attenuation of 60 dB and a 1-Hz transition band. The constant group delay introduced by the filters was compensated for prior to analysis.

Filtered recordings were segmented into 87 epochs of 4.156 s. Time-domain responses were obtained by weighted averaging across epochs using the Fmpi framework (Undurraga et al., 2026). For frequency-domain analyses, each epoch was transformed using a 4256-point fast Fourier transform (FFT), providing a spectral resolution of 0.24 Hz. The spectral components corresponding to the ITM rate (ITD-FR) and AM frequency (ASSR) were evaluated using the Fmpi statistical detector (Undurraga et al., 2026). Individual channel responses were characterised by the F-value, which is the ratio of the response variance to the post-average noise variance, and by the response latency. Response latency was estimated using the phase-delay procedure described in Undurraga et al. (2016).

Briefly, the phase at the response frequency was adjusted to compensate for the 1-ms acoustic delay introduced by the insert earphones. For ASSRs, an additional phase correction of *π*/2 radians was applied to account for the frequency-domain representation of a cosine waveform. No additional adjustment was applied to ITD-FRs. The adjusted phase (*ϕ_a_*) was used to estimate the phase delay (*ϕ_d_*):

Latency was subsequently calculated as:

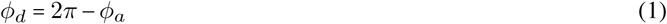

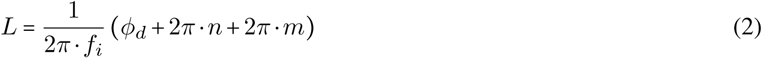

where *f_i_* denotes the response frequency, *n* resolves phase-wrapping ambiguities associated with noise, and *m* was set to 1 for ASSRs and 0 for ITD-FRs (Undurraga et al., 2016).

To quantify the overall strength of cortical activity, the energy across all sensors—indexed by the global field power (GFP)—was estimated (Lehmann and Skrandies, 1980). In addition, GFP facilitated direct comparison with predictions from the cortical population-coding model, which estimates aggregate neural activity rather than activity at individual recording locations (Undurraga et al., 2024).

### 2.5. Source analysis

Source estimation was performed on scalp topographies of the signed Fourier amplitudes at the ITD-FR and ASSR frequencies. Prior to source estimation, the Fourier amplitudes, originally referenced to Cz, were transformed to a common average reference. Cortical source activity was estimated separately for each participant and experimental condition using standardised low-resolution electromagnetic tomography (sLORETA; Pascual-Marqui, 2002; for a review, see Grech et al., 2008). sLORETA provides estimates of standardised current density at predefined locations within the cortical grey matter and hippocampus by applying a linear, spatially weighted transformation to the voltage distribution measured at the EEG sensor level. The method is based on a standardised implementation of minimum-norm current-density estimation (Asadzadeh et al., 2020; Bradley et al., 2016). As individual structural MRI scans were not available, source estimation was based on the MNI305 average brain template (Brain Imaging Centre, Montreal Neurological Institute). Electrode positions were registered to the MNI152 scalp coordinates and expressed in millimetres in a Cartesian coordinate system. The forward model comprised three concentric spheres, and the source space contained 6239 voxels with a spatial resolution of 5 × 5 × 5 mm^3^. An SNR of 1 was used to regularise the computation of the sLORETA inverse transformation matrix. The resulting standardised current-density maps were parcellated into 82 anatomical compartments representing cortical regions based on the Automated Anatomical Labelling atlas (AAL90) (Rolls et al., 2015). Following source estimation, cortical maps were peak-normalised separately for the ITD-FR and ASSR responses within each participant. For each participant and response type, the maximum source-activity value across all voxels and experimental conditions was identified, and all source values for that response type were divided by this common maximum. Consequently, the maximum value across conditions was set to 1, with all other values expressed relative to this maximum. Importantly, the same normalisation factor was applied to all experimental conditions within a given participant and response type, thereby preserving relative spatial and between-condition differences whilst removing between-participant differences in overall source magnitude. Separate normalisation was performed for the ITD-FR and ASSR because the ITD-FR source estimates were substantially larger than the ASSR estimates across conditions. Using a common scale for both response types would therefore have substantially reduced the visibility of the spatial distribution of the ASSR sources. Finally, group-level cortical maps were obtained by averaging the normalised source estimates across participants separately for the ITD-FR and ASSR responses.

### 2.6. Speech reception thresholds

Speech-in-noise performance was assessed using a digits-in-noise paradigm (Plomp and Mimpen, 1979; Denys et al., 2019). This test was selected because it requires relatively limited linguistic competence (Kaandorp et al., 2016) and is largely insensitive to whether English is the listener’s first or second language (Ramkissoon et al., 2002; Smits et al., 2016). Stimuli consisted of ten monosyllabic English digits (0-10, excluding 7 and zero pronounced as ‘oh’) spoken by a native Australian female speaker. Digits were presented in speech-shaped noise constructed from the average spectrum of all digit recordings (Figure 2g). The masker level was fixed at 65 dB SPL, whilst the speech level was adaptively varied. SRTs were measured for five ecological ITDs (0, −100, −200, −400, and −800 µs, with the sign indicating left-ear-leading ITD) and one *π*-phase condition (Figure 2h). ITDs were applied to the speech signal only, whilst the masking noise remained diotic.

Participants completed a digit-triplet recognition task using a two-down, one-up adaptive staircase that converged on 71% correct performance (Levitt, 1971). Each trial lasted 4 s and contained three randomly selected digits separated by 200-ms gaps, with approximately 900-ms noise-only segments at the beginning and end of each trial. The initial step size was 6 dB, which was reduced to 3 dB after two reversals and subsequently to 2 dB. Each track terminated after ten reversals at the final step size. The SRT was defined as the mean SNR of the final six reversals.

Three independent SRT estimates were obtained for each ITD condition, with starting SNR values of either 10 dB (very easy) or −30 dB (impossible). Final SRTs were calculated as the average of these three measurements.

Stimuli were delivered via the open-source “digits-in-noise” interface using the same playback hardware as in the EEG experiment. Each run required approximately 6 min, resulting in approximately 2 h of behavioural testing, including breaks.

### 2.7. Statistical analyses

Statistical analyses were performed using generalised linear mixed-effects (GLME) models implemented in R (R Core Team, 2026). Participant was included as a random effect in all models. Models containing multiple fixed effects were simplified using backward stepwise elimination based on Wald tests.

Amplitude measures were analysed using Gaussian error distributions. F-values and latency measures were analysed using Gamma distributions with log-link functions. Potential outliers, typically comprising fewer than 2% of observations, were identified using a 1.5-times-the-interquartile-range criterion and removed before model refitting. Model assumptions were assessed through visual inspection of residuals and simulation-based diagnostic procedures implemented in DHARMa (5000 simulations; Hartig, 2026). Post hoc comparisons were corrected for multiple testing using the false discovery rate (FDR) procedure.

Relationships between variables were evaluated using robust regression (Maechler et al., 2026; Koller and Stahel, 2011). Associations involving repeated observations within participants were assessed using repeated-measures correlation (Bakdash and Marusich, 2017). Statistical significance was defined as *α* = 0.05.

## 3 Results

### 3.1. ITD-FRs are dominated by low-frequency stimulus energy and are enhanced at higher modulation rates

Behavioural sensitivity to ITDs conveyed in the TFS of sounds is largely restricted to frequencies below approximately 1.3 kHz (Garner, 1951; Zwislocki and Feldman, 1956; Klumpp and Eady, 1956; Brughera et al., 2013). Similarly, objective measures of neural sensitivity to interaural coherence, defined as the moment-by-moment similarity of the TFS at the two ears, suggest that binaural processing is dominated by low-frequency sound energy (Dajani and Picton, 2006).

To investigate the dependence of the ITD-FR on sound frequency, we measured both the ITD-FR and the ASSR in response to stimuli with upper-cutoff frequencies of 1000, 2000, and 4000 Hz in a subset of six participants. Responses were also obtained using two amplitude-modulation (AM) rates, 40.42 and 80.84 Hz, motivated by previous reports that binaural steady-state responses were larger at higher than at lower modulation rates (Koerner et al., 2020). The modulation frequencies were selected such that the AM period was an integer multiple of both the stimulus sampling interval and the ITM rate.

Robust ITD-FRs were observed across all stimulus conditions (Figure 3a&b), with response detection rates reaching 100% at the right mastoid electrode. Although the ITD-FR was predominantly observed in the frequency domain at the ITM rate (6.74 Hz; Figure 3b), a subharmonic component at 3.37 Hz also became evident. This component reflects an asymmetry in response magnitude between transitions to and from the non-zero ITD, as evident in the time-domain traces (Figure 3a; Undurraga et al., 2024).

**Figure 3.**
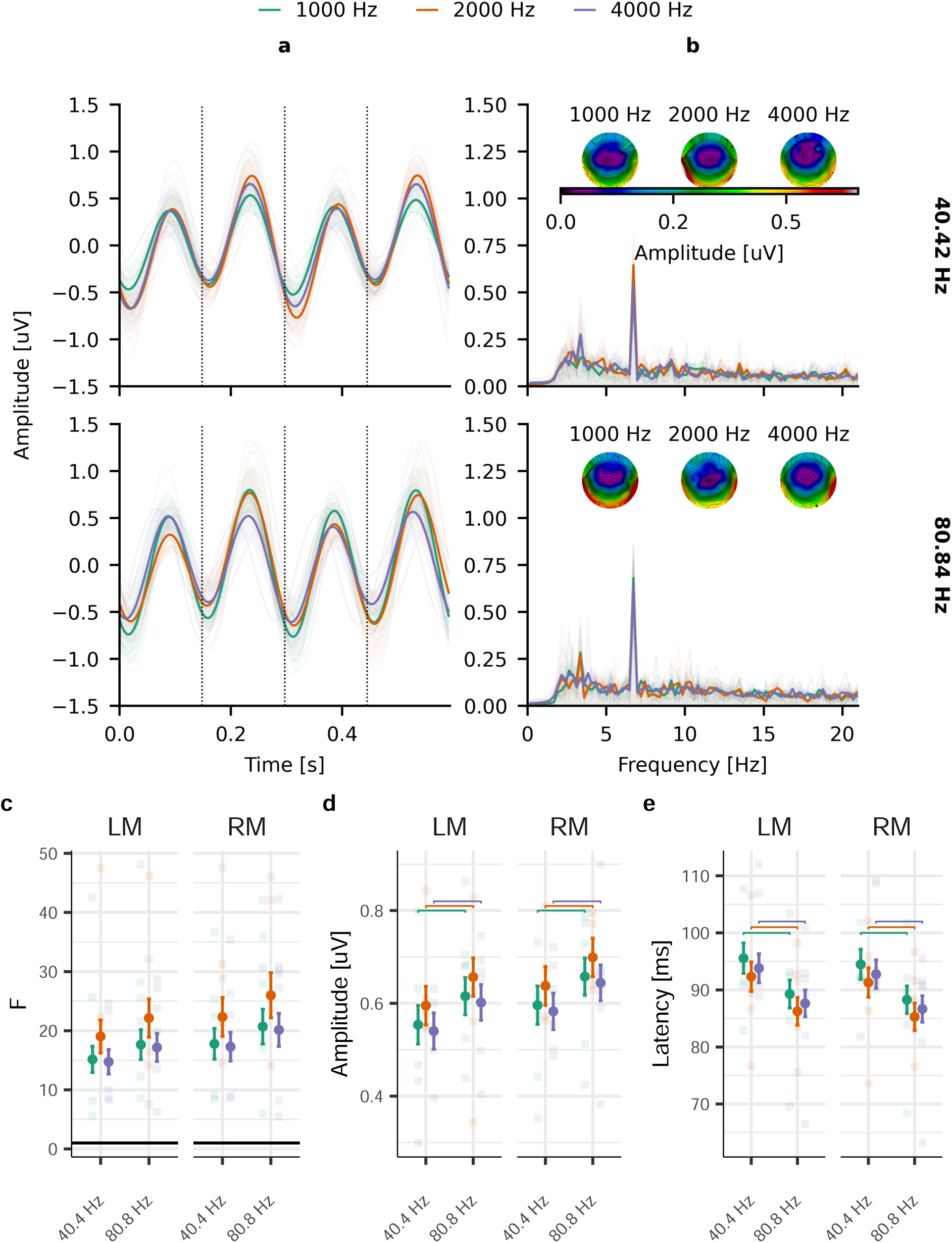
ITD-FRs for different stimulus bandwidths (upper-cutoff frequencies are indicated by the different colours). **a** Time-domain and **b** frequency-domain responses to 40.42 Hz AM (top) and 80.84 Hz AM (bottom), as labelled on the right. The ITD-FR can be observed in the frequency domain by the peak at 6.74 Hz. Waveforms (averaged across left and right mastoid channels) are shown for each participant (thin coloured traces) or averaged across participants (coloured lines). Time-domain traces show the course of the ITD-FR filtered between 2 and 8 Hz. The topographic maps in panel **b** show the ITD-FR amplitude averaged across all participants. F-values, amplitudes, and latencies for left (LM) and right (RM) mastoid channels are shown in panels **c**, **d**, and **e**, respectively. Individual data are shown by semitransparent coloured markers, whilst the mean and standard error of the GLME model are shown by the solid coloured markers and error bars. Significant post hoc differences (FDR-corrected) are shown by the horizontal coloured lines.

Consistent with the dominance of low-frequency energy in human ITD processing, we hypothesised that reducing the stimulus upper-cutoff frequency from 4000 to 1000 Hz would have little effect on the magnitude of the ITD-FR. Supporting this prediction, stimulus bandwidth had no significant effect on ITD-FR F-values, amplitudes, or latencies. In contrast, modulation frequency significantly affected both the magnitude and latency of the ITD-FR. Specifically, responses elicited using an 80.84 Hz AM rate exhibited larger amplitudes and shorter latencies than those elicited using a 40.42 Hz AM rate [amplitude: *χ*^2^(1) = 4.5, *p* = 0.033; latency: *χ*^2^(1) = 18.9, *p* < 0.001].

In contrast to the ITD-FRs, which exhibited larger responses at the higher modulation frequency, the ASSRs (100% detection rate) showed the opposite pattern and a strong dependence on modulation frequency (Sup. Figure 1). Specifically, ASSRs elicited at 40.42 Hz were substantially larger than those elicited at 80.84 Hz, resulting in significant effects of modulation frequency on ASSR F-values [*χ*^2^(1) = 40.4, *p* < 0.001], amplitudes [*χ*^2^(1) = 66.1, *p* < 0.001], latencies [*χ*^2^(1) = 366.5, *p* < 0.001], and GFP [*χ*^2^(1) = 41.6, *p* < 0.001]. Modulation frequency also interacted with stimulus bandwidth for ASSR amplitudes, latencies, and GFP. However, post hoc analyses revealed only limited effects of bandwidth after correction for multiple comparisons. Thus, whereas ASSRs were strongest at the conventional 40 Hz modulation rate, binaural ITD-FRs exhibited the opposite pattern, with larger responses observed at 80.84 Hz. This dissociation suggests that the neural mechanisms underlying the ITD-FR differ from those generating conventional envelope-following cortical activity. Based on these findings, subsequent experiments employed the 1000-Hz upper-cutoff stimulus modulated at 80.84 Hz.

### 3.2. ITD-FRs increase monotonically across the ecological range of ITD

Having demonstrated that the 1000-Hz upper-cutoff stimulus (900-Hz bandwidth) did not differ from stimuli with higher upper-cutoff frequencies and that 80.84-Hz AMs elicited larger ITD-FRs, we employed these parameters to investigate cortical responses across the ecological range of human ITDs (0, 100, 200, 400, and 800 µs), as well as a condition in which individual frequency components in our 1000-Hz upper-cutoff stimulus were phase-inverted (*π*-radian) across the ears. We found the ITD-FR to increase systematically with increasing ITD within the ecologically relevant range (Figure 4), with the smallest responses observed in the diotic 0 µs condition and the largest responses observed at 800 µs. Notably, the *π*-radian condition, in which all of the spectral components were phase inverted across the ears, generated the largest ITD-FR.

**Figure 4.**
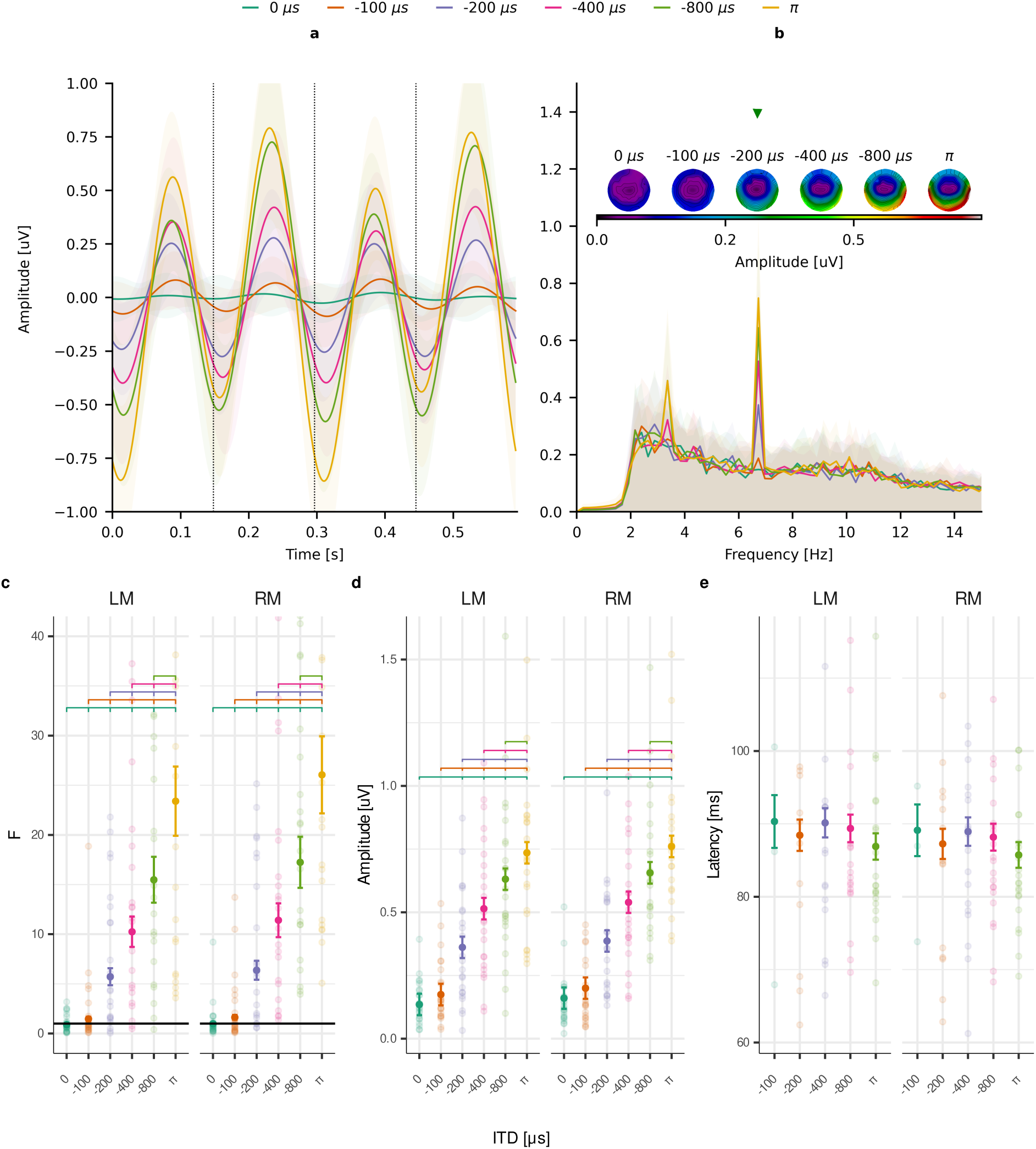
ITD-FRs for different ITDs. Time- and frequency-domain responses are shown in panels **a** and **b**, respectively. Waveforms are averaged across the left and right mastoid channels; individual traces are shown in grey and group averages in colour. Time-domain traces show the course of the ITD-FR filtered between 2.0 and 8.0 Hz. Frequency-domain traces show the ITD-FR (green marker at 6.74 Hz). ITD-FR amplitude topographic maps averaged across participants are shown in panel **b**. F-values, amplitudes, and latencies for left (LM) and right (RM) mastoid channels are shown in panels **c**, **d**, and **e**, respectively. Individual data points are shown by semitransparent coloured markers, whilst the mean and standard error of the GLME are shown by the solid coloured markers and error bars, respectively. Only significant post hoc differences (FDR-corrected) are shown by the horizontal coloured lines within panels **c**, **d**, and **e**.

GLME analyses confirmed a significant effect of ITD on both response F-values (Figure 4c; *χ*^2^(5) = 837.3, *p* < 0.001) and response amplitudes (Figure 4d; *χ*^2^(5) = 596.0, *p* < 0.001). In contrast, response latency (Figure 4e) remained stable across conditions, averaging approximately 88 ms, with no significant effect of ITD. Thus, increasing binaural disparity affected the magnitude of the cortical response without measurably altering its timing. Detection rates closely mirrored response magnitudes. Significant ITD-FRs were observed in all participants for the 800 µs and *π*-radian conditions, whereas the number of significant responses decreased progressively with decreasing ITD. Significant responses were observed in 19/23, 15/23, and 6/23 participants for the 400, 200, and 100 µs conditions, respectively.

These results demonstrate that the ITD-FR provides a graded neural representation of binaural disparity across the ecological range of human ITDs, whilst preserving a stable response latency.

To determine whether the dependence on ITD was specific to binaural processing, we examined the simultaneously recorded ASSRs. Unlike the ITD-FRs, ASSRs showed only modest variation across ITD conditions (Sup. Figure 2). Although mixed-effects analyses revealed statistically significant effects of ITD on ASSR F-values [*χ*^2^(5) = 14.5, *p* = 0.013], amplitudes [*χ*^2^(5) = 12.0, *p* = 0.035], and latencies [*χ*^2^(5) = 18.7, *p* = 0.002], the magnitude of these effects was small compared with that observed for the ITD-FRs, and post hoc analyses identified only isolated differences between conditions. Recording channel significantly affected ASSR measures, with higher F-values (≈ 37%) and slightly shorter latencies (by ≈ 100 µs) observed at the right than at the left mastoid electrode. Importantly, ASSR detection rates remained uniformly high across ITD conditions, ranging from 21/23 to 23/23 participants.

Overall, the relatively small ITD-related changes observed in the ASSRs contrast with the monotonic growth of the ITD-FRs, supporting the interpretation that the latter specifically reflect neural processing of ITD rather than general changes in neural responsiveness.

Consistent with previous MEG findings (Undurraga et al., 2024), source analyses (see Methods) indicated that ITD-FRs (Figure 5a) originated predominantly in the auditory cortex and adjacent temporal regions, including the inferior temporal gyrus, middle temporal gyrus, temporal pole, lateral aspect of the superior temporal gyrus, Heschl’s gyrus, planum temporale, and the transverse temporal sulcus, with stronger activity in the right hemisphere. ITD-FR source strength also increased with increasing ITD magnitude (not shown). Cortical source estimates were also obtained for the ASSRs (Figure 5b) and remained relatively stable across ITDs. Note that the source space was restricted to the cortex and hippocampus; the cortical localisation of the 80-Hz ASSR, which is thought to arise predominantly from brainstem generators (Herdman et al., 2002), therefore reflects a constraint of the source model rather than evidence of cortical generation.

**Figure 5.**
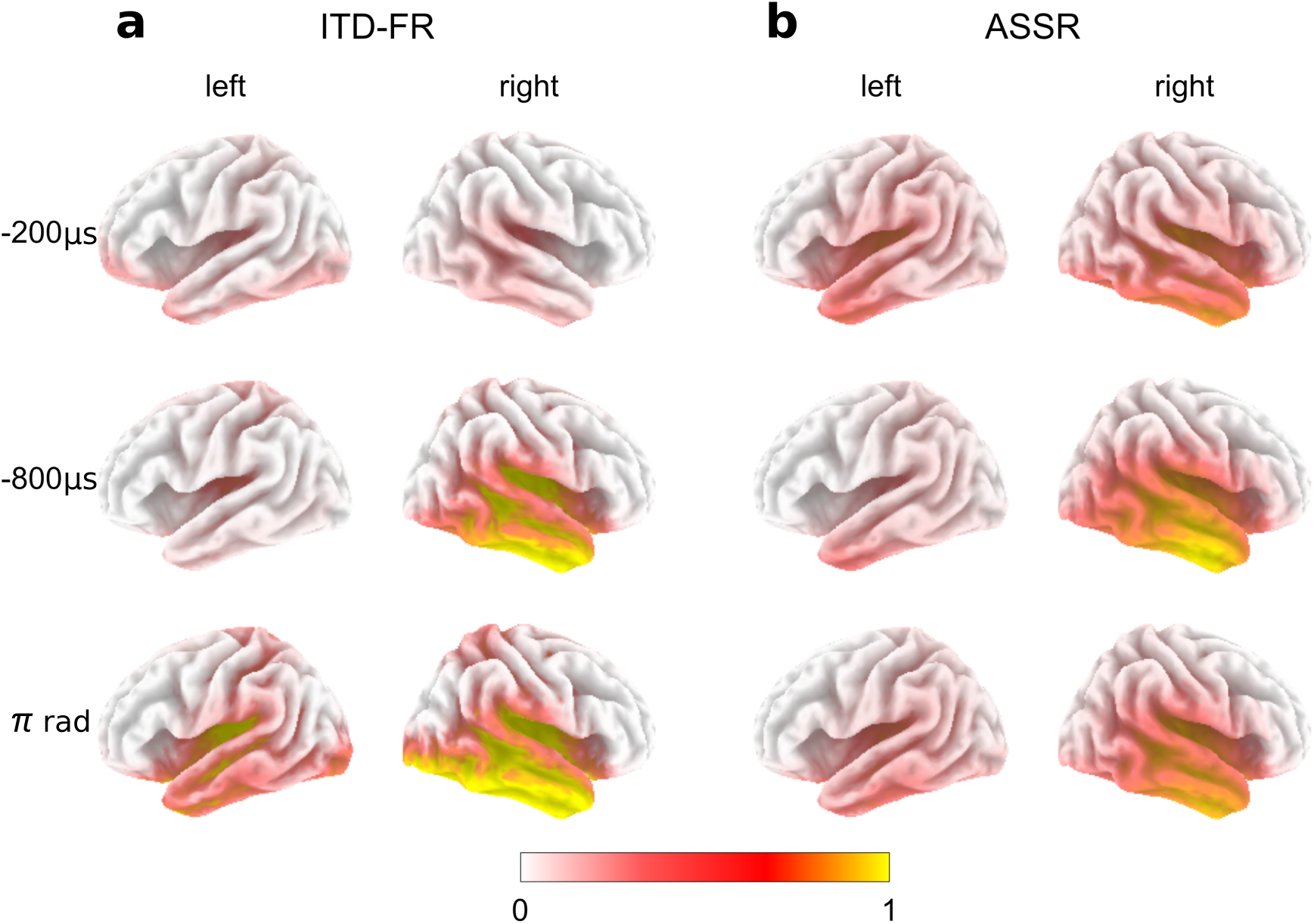
Source analysis of ITD-FRs and ASSRs. **a**, ITD-FR, and **b**, ASSR for the −200 µs and −800 µs ITD conditions and the anti-phasic (*π*) condition, as indicated on the left of each panel. Left and right hemispheres are indicated above the panels. Source estimates were computed separately for each participant at the respective frequencies of interest—6.74 Hz for ITD-FRs and 80.84 Hz for ASSRs—and subsequently normalised and averaged across participants, represented by the colour scale shown in the colour bar. Note that source analyses for ecological ITDs are only shown at near threshold (−200 µs) and at maximal ITD.

The differential sensitivity of ITD-FRs and ASSRs to ITD was also evident in the GFP analysis (Figure 6a, b). ITD-FR GFP increased significantly with ITD [*χ*^2^(5) = 372.4, *p* < 0.001], rising from 0.43 µV in the diotic condition to 1.49 µV at 800 µs and 1.71 µV in the *π*-radian condition. Relative to the diotic condition, GFP increased more than threefold at 800 µs and approximately fourfold in the *π*-radian condition.

**Figure 6.**
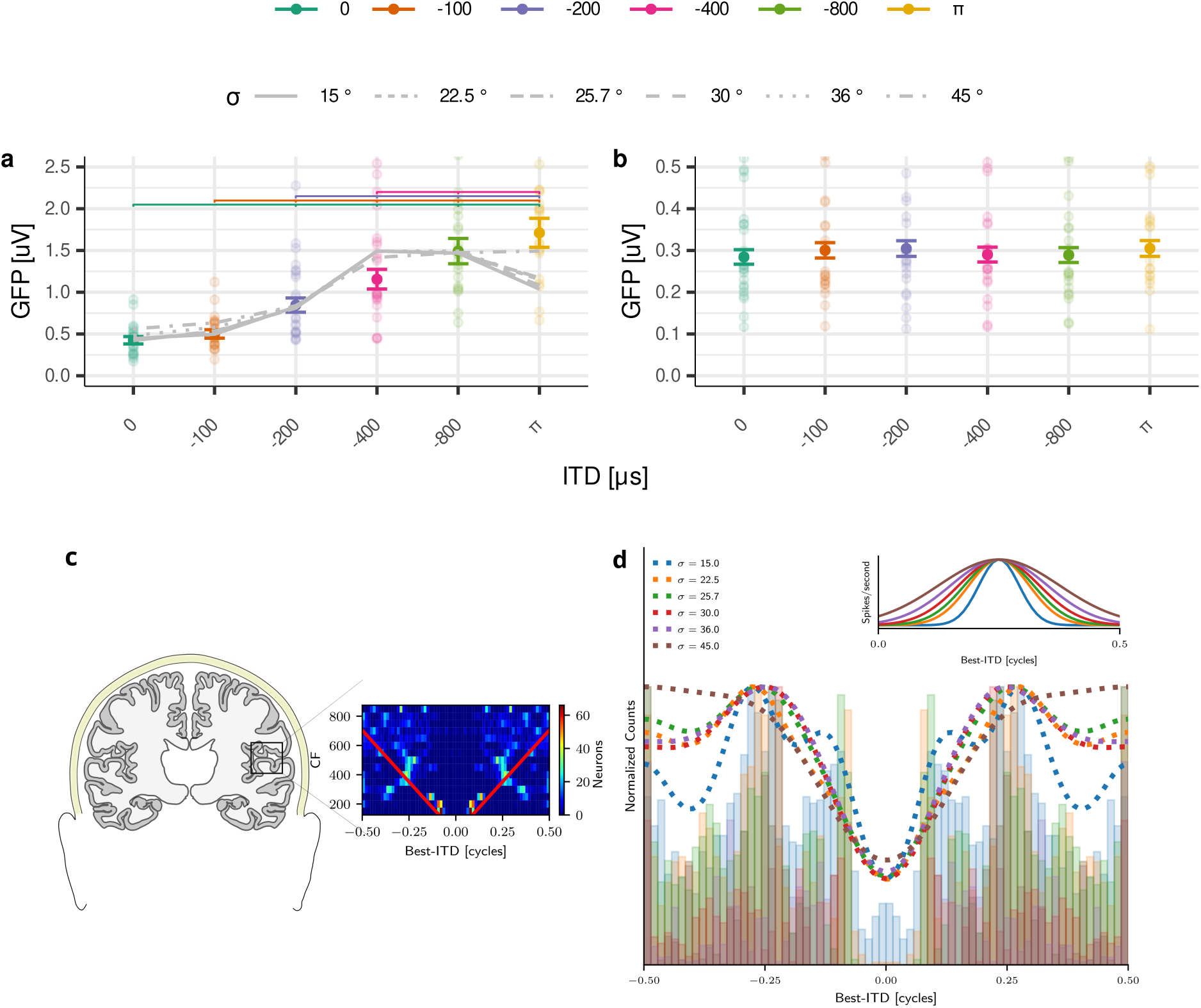
GFP as a function of ITD for **a**, ITD-FRs and **b**, ASSRs. Individual data are shown by the semitransparent coloured points, whilst the mean and standard error of the GLME model are shown by the solid points and error bars, respectively. Significant post hoc comparisons are shown by the horizontal bars (FDR-corrected). The grey lines show the GFP predicted by a computational model of ITD-sensitive cortical auditory neurons (**c** & **d**). **c** Distribution of ITD-sensitive model cortical neurons fitted to MEG ITD-FRs from humans with characteristic frequencies (CFs) and best-ITDs—as a fraction of the period of the CF—confined to the *π*-limit (Undurraga et al., 2024). The neural population shown in **c** employed a canonical ITD spike-rate with a width of *σ* = 22.5° (panel **d**, inset). **d** Histogram of predicted neurons’ best-ITDs under the *π*-limit for various canonical function widths (*σ* ranging from 15°to 45°). The average activity across CFs is shown by the dashed black line.

In contrast, ASSR GFP (Figure 6b) remained stable across ITD conditions and was not significantly affected by ITD [*χ*^2^(5) = 3.7, *p* = 0.588]. Together, these data indicate that the strong ITD dependence observed in the EEG recordings was specific to the binaural response and was not present in the simultaneously measured ASSR.

### 3.3. Cortical population coding accurately predicts ITD-FR magnitude

A central aim of this study was to determine whether the dependence of ITD-FR magnitude on ITD we observed could be explained by a population model of cortical neural coding developed to account for cortical activation measured using MEG in NH human listeners (Undurraga et al., 2024). The model comprises populations of auditory cortical neurons in the left and right hemispheres whose frequency-dependent preferences for ITD, defined as the ITD evoking a maximum response, are constrained by the *π*-limit (McAlpine et al., 2001; Harper et al., 2014).

The *π*-limit—a frequency-dependent representation of ITDs demonstrated in a broad range of mammalian species using invasive electrophysiological techniques—represents the proposed upper limit of internal delays that can match and offset external ITDs imposed on the stimulus. In the model, neural tuning was modelled using Gaussian spike-rate functions similar to those observed throughout the binaural auditory pathways, including the medial superior olive (MSO), lateral superior olive (LSO), dorsal nucleus of the lateral lemniscus (DNLL), inferior colliculus (IC), and auditory cortex in other mammalian species (Fitzpatrick and Kuwada, 2001; McAlpine et al., 2001; Tollin and Yin, 2005; Siveke et al., 2006; Siveke et al., 2008; Harper et al., 2014). The model employed 200 cortical neurons per characteristic frequency (100 per hemisphere), with characteristic frequencies ranging from 150 to 850 Hz in 50-Hz steps (Harper and McAlpine, 2004). Best-ITD distributions were identical to those used in the original MEG study (Undurraga et al., 2024). GFP predictions were obtained by summing activity across the model population for each stimulus condition.

Despite having been fitted using an independent MEG dataset obtained with substantially larger ITDs (500-4000 µs, in steps of 500 µs), the model accurately reproduced the growth of cortical activity observed in the present EEG recordings. Specifically, model predictions closely matched the observed GFP values across the ecological range of ITDs.

Correlations between predicted and observed GFP values ranged from *R*^2^ = 0.91 to 0.93 [Pearson’s correlation, *p* ≤ 0.01] when the *π* condition was excluded. Consistent with the hypothesis that the range of internal delays encoding ITDs is matched to ecologically relevant ITDs, the correlation between predicted and observed GFP values was lower when the *π* condition was included, although it remained highly significant with *R*^2^ values between 0.6 and 0.91 [Pearson’s correlation, *p* < 0.05 for all models except that with *σ* = 15°].

The strong correspondence between model predictions and measured GFP indicates that a common population-coding framework can account for cortical representations of ITD across stimulus conditions and recording modalities. Notably, these predictions were generated without optimisation of model parameters for the present EEG dataset. The model therefore provides a genuine out-of-sample prediction of cortical activity across both recording modalities and stimulus ranges. This agreement suggests that the neural coding principles identified previously using MEG generalise to EEG measurements and remain valid within the ecological range of ITDs encountered during natural listening.

### 3.4. SRTs improve with ITD and covary with cortical activity

We next examined the relationship between cortical responses and binaural benefits for speech perception in noise. Speech understanding in background noise is well known to benefit from spatial separation of the attended speech from sources of noise, including other talkers, and this benefit increases with increasing separation.

Accordingly, we found that SRTs improved systematically with increasing ITD (Figure 7a); average SRTs improved from −7.4 dB SNR in the diotic condition to approximately −11.7 dB SNR at 400 µs and 800 µs, with a further improvement to −13.4 dB SNR in the *π* condition. Within-participant improvements ranged from 4.1 to 8.8 dB across ITDs, and mixed-effects modelling confirmed a strong effect of ITD on behavioural performance [*χ*^2^(5) = 908.4, p < 0.001].

**Figure 7.**
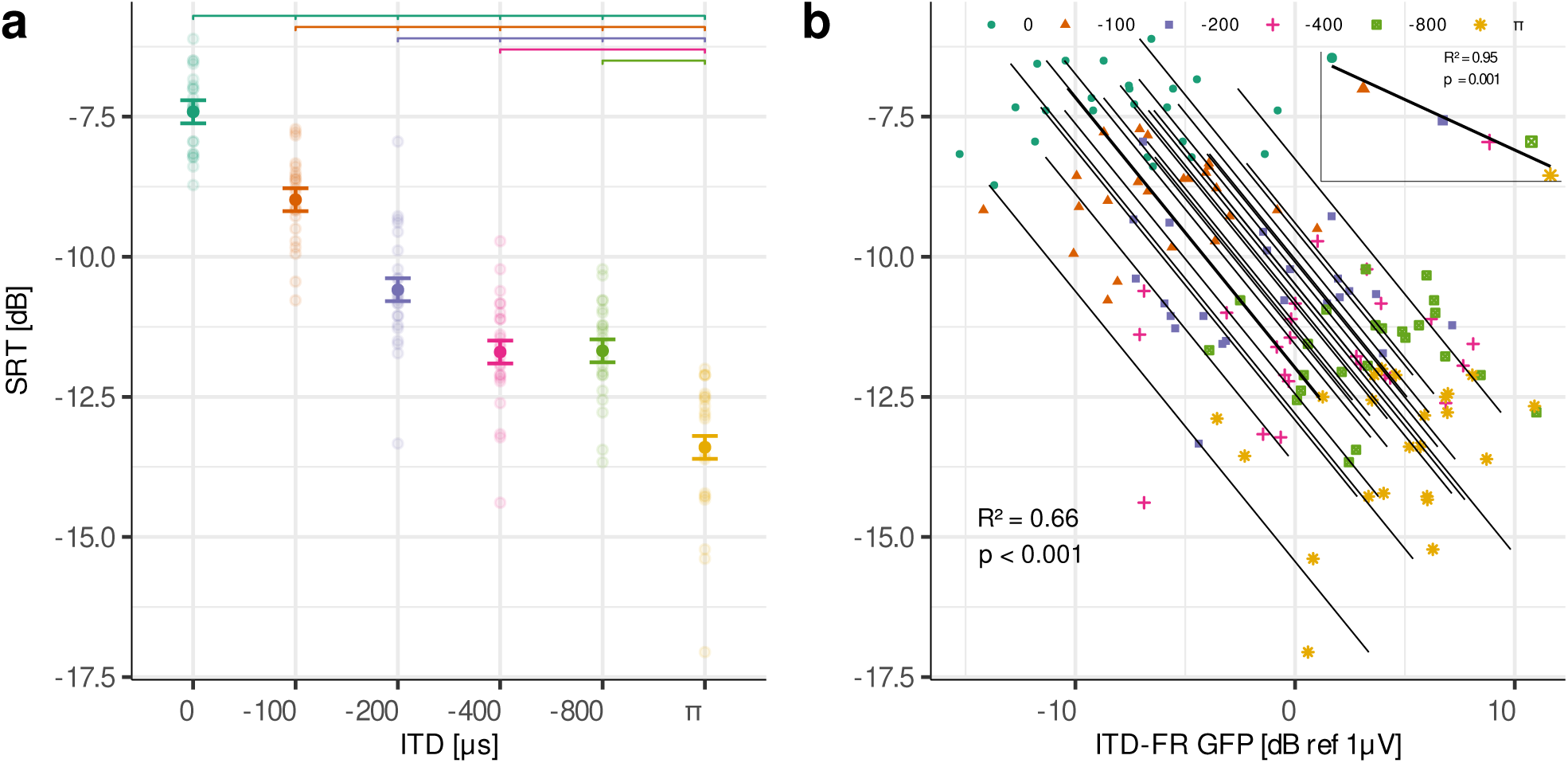
**a** SRTs as a function of ITD. Individual SRT values are shown by the semitransparent coloured points, whilst the mean and standard error of the GLME model are shown by the solid points and error bars, respectively. Significant post hoc comparisons are shown by the horizontal coloured bars (FDR-corrected). **b** Relationship between ITD-FRs and SRTs. SRTs are shown as a function of the GFP of the ITD-FR. Individual data points show the SRTs per participant and ITD, whilst the solid lines show the fitted model for each participant. Different ITDs are indicated by shape and colour. The inset shows the correlation between the grand-average values for the two modalities.

Critically, behavioural performance closely paralleled our EEG measurements (Figure 7b), with a repeated-measures correlation analysis revealing a strong relationship between the GFP of the ITD-FRs and SRTs [*R*^2^ = 0.66, *p* < 0.001]. This association was also evident in the grand-average analysis, for which robust regression yielded *R*^2^ = 0.95 [*p* = 0.001].

Model predictions likewise tracked behavioural performance, with significant correlations observed between predicted cortical activity and average SRTs across all model configurations. *R*^2^ values ranged from 0.70 (*σ* = 15°) to 0.88 (*σ* = 45°) when all ITD conditions were included, and from 0.89 (*σ* = 45°) to 0.94 (*σ* values ranging from 22.5° to 30°) when only ecological ITDs were included in the correlation analysis [*p* < 0.05 in all cases]. Within-participant correlation analyses revealed significant associations between SRTs and ITD-FRs in 17 of 23 participants, with *R*^2^ values ranging from 0.49 to 0.99.

### 3.5. Exploratory analysis of hearing status

The development of objective measures to understand or quantify difficulties with listening in noise remains elusive, especially when hearing sensitivity is normal or near normal. Binaural measures, particularly those that depend on temporal processing, have been proposed as potential biomarkers for cochlear synaptopathy or hidden hearing loss, specifically because the exquisite temporal requirements of tracking and comparing small differences in the timing of sounds at the two ears might provide early evidence of damage to structures and processes not evident in standard hearing tests such as the audiogram. To this end, we investigated whether hearing status influenced behavioural or electrophysiological outcomes. Specifically, we investigated whether the standard hearing-screening measures (PTA and DPOAE) could explain some of the variance in the data. Participants were divided into three groups according to their audiometric profiles. The HL group (n = 4) comprised participants with at least one air-conduction threshold exceeding 20 dB HL. These participants had elevated thresholds at the highest frequencies (6-8 kHz). For the remaining participants—all of whom had pure-tone air-conduction thresholds within the normal range—a four-frequency pure-tone average (4PTA) was calculated across ears (500-4000 Hz).

Participants with 4PTAs better than the sample median were assigned to the *better-NH* group (n = 7), whilst those with 4PTAs poorer than the median were assigned to the *poorer-NH* group (n = 8). Participants whose 4PTAs equalled the median (n = 4) were excluded from the grouping analysis.

As expected, the *better-NH* group exhibited slightly lower (better) thresholds across most audiometric frequencies than the *poorer-NH* group, except at 6 kHz, whilst the largest differences in DPOAE levels between groups were observed at the highest frequencies.

Having established these groups, we determined whether hearing status influenced speech-in-noise performance or cortical responses to ITD. Across all groups, SRTs improved systematically with increasing ITD across the ecological range, reaching a plateau at 400 µs and improving further in the *π* condition (Figure 8a). GLME analyses revealed a significant effect of ITD on SRTs but no significant effect of hearing group. Similar results were obtained when binaural intelligibility-level differences were analysed relative to the no-ITD condition, indicating comparable binaural benefits across groups.

**Figure 8.**
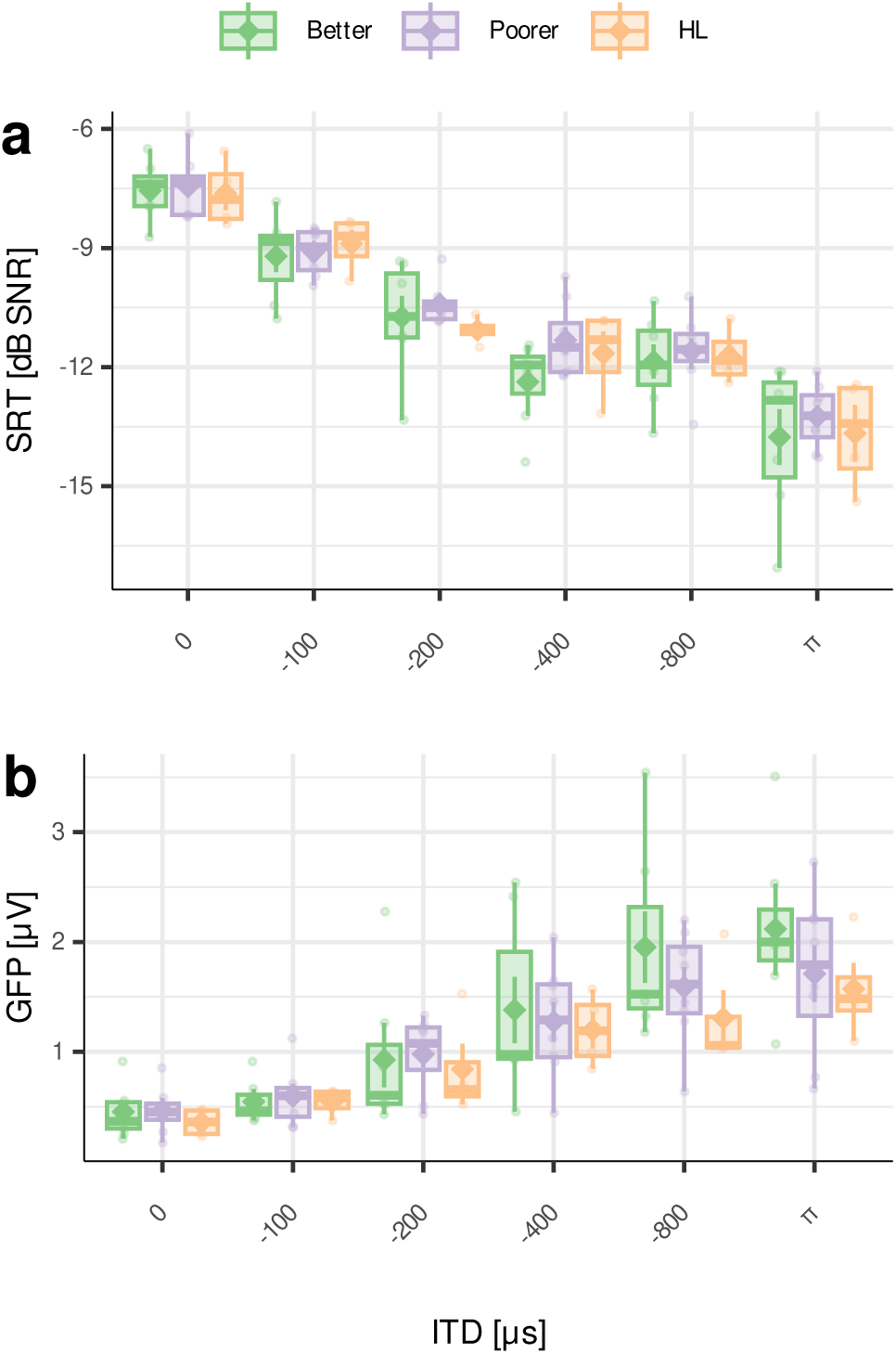
**a**, SRTs and **b**, ITD-FR GFP as a function of ITD for the three hearing groups (better-NH, green; poorer-NH, purple; HL, orange). Boxes indicate the interquartile range, with the horizontal line marking the median, and whiskers extend to the most extreme values within 1.5 times the interquartile range. Individual participants are shown by the semitransparent coloured points, whilst the mean and standard error of the data are shown by the solid points and error bars, respectively.

We next assessed whether hearing status influenced the physiological measures. ITD-FR GFP increased monotonically with ITD in all three groups (Figure 8b). Although visual inspection suggested a tendency towards smaller responses in the HL group for the *π* condition, hearing group did not significantly affect ITD-FR GFP.

Similar results were obtained when analysing the ITD-FR difference between the *π* and diotic conditions or when directly comparing ITD-FRs between groups in the *π* condition.

We next examined whether individual differences in electrophysiological sensitivity to ITD were associated with speech-in-noise performance. For each participant, we identified the lowest ITD at which a significant ITD-FR was detected at either the left or right mastoid electrode and assessed its association with SRTs across ITD conditions. No significant associations were observed at any ITD. We also investigated whether the slopes of ITD-FR GFP and SRT, obtained from linear fits as a function of ITD, were associated. Again, no significant association was observed.

Identical analyses on ASSRs showed no significant effect of hearing group.

Together, these results indicate that the relationships between ITD, cortical responses, and speech-in-noise performance were largely preserved across the range of hearing abilities represented in the present cohort. However, given the relatively small number of participants with elevated audiometric thresholds and the predominantly high-frequency nature of the hearing loss, the present dataset was not optimised to detect subtle hearing-related differences in binaural processing.

## 4 Discussion

We investigated the neurophysiological representation of ITDs within the ecological range of human binaural hearing and examined its relationship to speech-in-noise understanding. Four principal findings emerged. First, ITD-FRs were largely determined by low-frequency sound energy and were enhanced when elicited using higher (80 Hz) compared with lower (40 Hz) modulation rates.

Second, the magnitude of the ITD-FR increased monotonically with increasing ITD, providing an objective neural representation of binaural disparity across the ecological range encountered during natural listening.

Third, behavioural benefits in SRTs closely mirrored changes in ITD-FR magnitude, revealing a strong relationship between cortical representations of binaural cues and binaural release from masking.

Finally, neural responses were accurately predicted by a computational model whose parameters were derived from an independent MEG dataset, demonstrating substantial generalisation across recording modalities and stimulus ranges. Together, these findings establish the ITD-FR as a robust neural correlate of binaural processing that captures behaviourally relevant spatial information.

### 4.1. ITD-FRs are dominated by low-frequency binaural information

Manipulating stimulus bandwidth had little effect on ITD-FR amplitude once frequencies above 1 kHz were removed, indicating that the response is elicited primarily by low-frequency sound energy. This finding is consistent with fundamental properties of the human binaural system. Sensitivity to ITDs conveyed in the TFS rapidly deteriorates above approximately 1 to 1.5 kHz (Garner, 1951; Zwislocki and Feldman, 1956; Klumpp and Eady, 1956; Brughera et al., 2013), reflecting physiological constraints associated with neural phase locking and binaural coincidence detection. Consequently, low-frequency channels convey most of the information accessible to the brain mechanisms responsible for ITD-based localisation and binaural unmasking (Grothe et al., 2010).

The current data are consistent with electrophysiological studies of interaural coherence and interaural phase processing, which also report a dominant contribution of low-frequency stimulus components to cortical binaural responses (Dajani and Picton, 2006; Chait et al., 2005; Chait et al., 2007; Salminen et al., 2018; Lertpoompunya et al., 2022; Luke et al., 2022). The absence of a substantial influence of stimulus bandwidth on the magnitude of the ITD-FRs suggests that ITD-FRs principally reflect neural mechanisms specialised for processing temporal information conveyed in the fine structure of low-frequency sounds rather than acoustic energy per se. This interpretation is further supported by the stability of the ITD-FR latency across bandwidths, suggesting a common neural generator despite changes in the spectral content of the stimulus.

Importantly, in this regard, ITD-FR amplitudes were larger at 80-Hz than 40-Hz modulation rates. This result contrasts with the conventional behaviour of auditory steady-state responses, which were strongest at 40 Hz, but is consistent with previous observations obtained using interaural phase-modulation paradigms (Haywood et al., 2015; Undurraga et al., 2016; Vercammen et al., 2018; Koerner et al., 2020). A plausible explanation is that the higher modulation rate, with its steeper stimulus envelope, provides a tighter temporal distribution of action potentials phase-locked to the TFS of monaural inputs to binaural neurons, ultimately enhancing the salience of ITD transitions (Haywood et al., 2021).

More generally, the dissociation between ASSRs and ITD-FRs reinforces the idea that the latter reflect specialised binaural-processing mechanisms rather than a simple consequence of stimulus modulation.

### 4.2. Cortical responses scale with ecologically relevant ITDs

The most prominent finding was the monotonic increase in ITD-FR magnitude as ITD increased from 0 to 800 µs. Response amplitudes increased approximately fivefold across this range, with near-ceiling detection rates for the largest ITDs. Importantly, response latency remained remarkably stable despite large changes in response magnitude, suggesting that stimulus ITD primarily modulates the strength rather than the timing of cortical activity. This is consistent with source analyses indicating ITD-FR activation in the inferior temporal gyrus, middle temporal gyrus, temporal pole, lateral aspect of the superior temporal gyrus, Heschl’s gyrus, the planum temporale, and the transverse temporal sulcus, similar to that reported in MEG data from adult NH listeners (Undurraga et al., 2024).

Our data support the use of modulations in interaural phase and interaural coherence to elicit cortical responses (Ross et al., 2007; Ross, 2008; Haywood et al., 2015; Undurraga et al., 2016; Salminen et al., 2018; Luke et al., 2022) by demonstrating a continuous neural representation of ITD spanning the range typically available to human listeners in natural acoustic environments (Harper and McAlpine, 2004; Grothe et al., 2010; Brughera et al., 2013). Notably, however, whilst earlier studies demonstrated cortical sensitivity to discrete changes in binaural configurations, our data reveal a graded neural code whose magnitude systematically tracks the spatial disparity between the ears.

The monotonic growth observed in the global field power is particularly notable because it differs from classical place-code interpretations based on labelled-line models, including those positing a uniform or even zero-centred distribution of ITD detectors in the human brain. Instead, the findings are more consistent with theories proposing that the auditory cortex represents source location through the activity of a population of neurons exhibiting heterogeneous ITD preferences (McAlpine et al., 2001; Harper and McAlpine, 2004; Harper et al., 2014; Undurraga et al., 2024). Under such a framework, increasing the ITD is expected to generate larger changes in cortical population activity, resulting in larger macroscopic electrophysiological responses for ITDs within the ecological range and a damped, non-monotonic pattern for ITDs beyond the ecological range (Undurraga et al., 2024). Our data extend this framework by demonstrating that the monotonic portion of this predicted response function is sufficient to explain both cortical activity and speech-in-noise benefits across naturally occurring ITDs.

### 4.3. ITD-FRs are associated with binaural release from masking

A major contribution of the present study is the demonstration that neural responses to ITD changes reflect behavioural improvements in speech intelligibility. SRTs improved substantially as ITD increased (Licklider, 1948; Bronkhorst, 2000; Culling et al., 2004; Bronkhorst, 2015; Ewert et al., 2017), with gains of ∼4.3 dB across the ecological ITD range and increasing further to ∼6 dB when the target speech was presented with an interaural phase inversion. Remarkably, the relationship between SRTs and ITD-FR magnitude was strong both at the group level and within most individual participants.

These findings suggest that ITD-FRs capture neural computations directly relevant to auditory scene analysis (Bregman, 1990; Shinn-Cunningham, 2008; Bizley and Cohen, 2013). Binaural unmasking depends on the ability of the auditory system to exploit differences in the binaural configurations of target and masker signals (Licklider, 1948; Durlach, 1963; Culling et al., 2004; Ewert et al., 2017), thereby enhancing the perceptual segregation of competing sound sources. The close relationship between ITD-FR magnitude and speech-in-noise performance suggests that the cortical activity indexed by the ITD-FR is functionally relevant to binaural listening. Across conditions, larger ITDs evoked larger cortical responses and were accompanied by greater improvements in speech intelligibility. Moreover, the observation that both neural and behavioural measures were consistent with predictions from the same population-coding model supports the idea that common coding principles may underlie cortical representations of binaural disparity and their perceptual consequences. Interestingly, the relationship between cortical activity and behavioural performance was not strictly linear across the entire range of ITDs. Whereas ITD-FR magnitude continued to increase between 400 and 800 µs, behavioural performance approached a plateau over the same range. One interpretation is that, whilst cortical population activity continued to increase, the additional spatial information yielded diminishing perceptual benefits as the imposed ITDs approached the upper limit of naturally occurring ITDs dictated by head size. Future studies measuring SRTs across a wider range of ITDs, including supra-ecological values, may help clarify how cortical and perceptual representations are modulated by ITD. The ability of a simple EEG measure to predict binaural speech-in-noise benefit raises the possibility that ITD-FRs could, if validated across different listener populations, provide an objective index of functional binaural hearing in situations where reliable behavioural measurements are difficult to obtain. Such an approach may prove particularly valuable in populations for whom behavioural testing is limited by age, cognitive status, language proficiency, or reduced task engagement.

Previous studies have reported relationships between electrophysiological measures of binaural processing and spatial-hearing performance (Papesh et al., 2017; Vercammen et al., 2018; Koerner et al., 2020). However, most have relied on interaural phase or envelope manipulations that are only indirectly related to everyday listening. By demonstrating a quantitative relationship between cortical responses and speech intelligibility for naturally relevant ITDs, the present results strengthen the link between objective neural measures and real-world binaural function.

### 4.4. Population coding within the *π*-limit explains the observed responses

A particularly important aspect of the present findings is the close agreement between measured ITD-FRs and predictions from the cortical population model. The model accurately predicted the increase in cortical activity across the ecological range of ITDs despite its parameters having been derived independently from MEG recordings obtained using substantially larger ITDs. Consequently, the agreement between predictions and measurements represents a stringent test of the underlying coding hypothesis rather than a descriptive fit. Such cross-dataset generalisation is rarely demonstrated in studies of human auditory spatial coding and provides support for the biological validity of the proposed population-coding framework.

The model is based on a distribution of cortical neurons with best ITDs constrained by the *π*-limit, a coding strategy previously proposed to maximise sensitivity to naturally occurring binaural disparities (McAlpine et al., 2001; Harper and McAlpine, 2004; Harper et al., 2014).

The ability of this framework to account for both the current electrophysiological recordings and behavioural performance suggests that human cortical representations of ITD are governed by coding principles that remain stable across stimulus conditions and measurement modalities (Undurraga et al., 2024). Together, these findings suggest that cortical population coding provides a common framework linking cortical representations of ITD to behaviourally relevant speech-in-noise benefits.

The rationale for analysing model performance separately with and without the *π*-IPD condition is that the distribution of best ITDs used in the model was originally optimised using ITD stimuli alone. Consequently, the model was not explicitly designed to account for responses elicited by interaural phase inversions, which differ qualitatively from the ITD cues used to fit the model.

The reduced accuracy observed when the *π* condition was included is therefore informative, especially given that this condition elicits maximum binaural unmasking when narrowband signals are interaurally inverted in phase or when the target signals are diotic and the interaural phase of each frequency component in the masking noise is inverted. Notably, under natural listening conditions, most frequency components would be in a suboptimal interaural-phase configuration for maximum binaural unmasking. Only at a frequency of 625 Hz would our largest ITD of 800 µs be binaurally antiphasic; frequencies below 625 Hz would be less completely out of phase, and frequencies above 625 Hz would be more so. Despite this, and given that maximum binaural unmasking is typically observed for signals in the 250–500-Hz region (Hirsh, 1948; Wilbanks, 1979), for which an antiphasic signal would represent a supra-ecological ITD of 1000 µs, the model fit is best for a neural distribution of ITD detectors constrained to the physiological range. Finally, it is also possible that, unlike ecological ITDs, an interaural phase inversion introduces binaural disparities that may recruit neural populations not explicitly represented in the model. In particular, the reduction in predictive accuracy for the *π*-IPD condition could reflect the contribution of neural populations not represented in the model, including neurons with tuning characteristics resembling those reported in the LSO, where responses can be maximal for IPDs approaching *π* radians (Tollin and Yin, 2005).

Thus, deviations between model predictions and measurements at extreme IPDs may reveal additional neural mechanisms contributing to binaural processing.

### 4.5. Hearing status and individual variability

Although exploratory analyses suggested trends towards reduced neural responses in participants with poorer hearing, hearing group did not significantly affect either ITD-FRs or behavioural outcomes. This absence of a significant effect should be interpreted cautiously. The participants were predominantly young adults with clinically normal hearing, and the subgroup with elevated thresholds was small and largely characterised by mild high-frequency losses. Consequently, the study was not optimised to detect hearing-related differences in binaural processing.

Nevertheless, the substantial variability observed across individuals suggests that ITD-FRs may be sensitive to interindividual differences in binaural function. Future research involving older listeners and participants with more pronounced sensorineural hearing loss (Babkoff et al., 2002; Vercammen et al., 2018; Koerner et al., 2020; Ross, 2018; Tolnai et al., 2024) will be important in determining whether ITD-FRs can serve as an objective marker of degraded temporal fine-structure processing or reduced spatial-hearing abilities (Bharadwaj et al., 2015; Bernstein and Trahiotis, 2016).

### 4.6. Limitations and future directions

Several limitations warrant consideration. First, all participants were young adults with largely normal hearing, limiting conclusions regarding ageing and hearing impairment. Second, the study employed a single speech-in-noise paradigm and a restricted range of spatial configurations. Future investigations should determine whether the relationship between ITD-FRs and behaviour generalises to more complex listening scenarios involving multiple competing talkers and dynamic spatial cues. Finally, although SRTs and ITD-FRs were strongly associated, the correlational nature of these measurements does not permit causal conclusions regarding the neural mechanisms underlying binaural release from masking. Future investigations employing perturbational approaches or longitudinal manipulations of binaural processing may help establish whether the neural activity captured by the ITD-FR directly contributes to speech-in-noise performance.

### 4.7. Conclusions

The present study demonstrates that cortical responses to periodic ITD changes provide a robust neural representation of binaural disparity across the ecological range of human hearing. Importantly, these responses are associated with behaviourally relevant speech-in-noise benefits and are accurately explained by a cortical population-coding model derived independently from previous MEG measurements. Together, the results suggest that a common cortical coding framework links neural representations of auditory space to perception, and they establish the ITD-FR as a promising objective marker of functional binaural hearing.

## Acknowledgements

This study was supported by an Australian Research Council Laureate Fellowship (Grant No. FL160100108). Matías Zañartu was supported by ANID CIA250006. The authors thank Joaquín Valderrama and the National Acoustic Laboratories (NAL) for sharing their recordings of the English numbers used in the behavioural test.

## Author contributions

J.U., L.V.Y., and D.M. conceptualised and designed the experiments. J.L. performed the behavioural and neurophysiological experiments. J.U., J.L., L.V.Y., and P.P. analysed behavioural and neurophysiological data. J.U. wrote the manuscript with input from all authors.

## Declaration of interests

None.

## Data availability

Complete datasets will be made publicly available on the date of publication.

## Code availability

All methods described in this study are implemented in pEEGy, an open-source Python package developed for the analysis and simulation of electroencephalography data and evoked responses. The pEEGy source code is publicly available and maintained under an open-source licence. The version used for the analyses reported here is archived with a persistent digital object identifier (10.5281/zenodo.19512653), enabling reproducibility of the results. Documentation and usage examples are provided with the software. The specific source code used to generate all figures and statistical analyses will be publicly available on the date of publication.

## Supplementary figures

**Sup. Figure 1.**
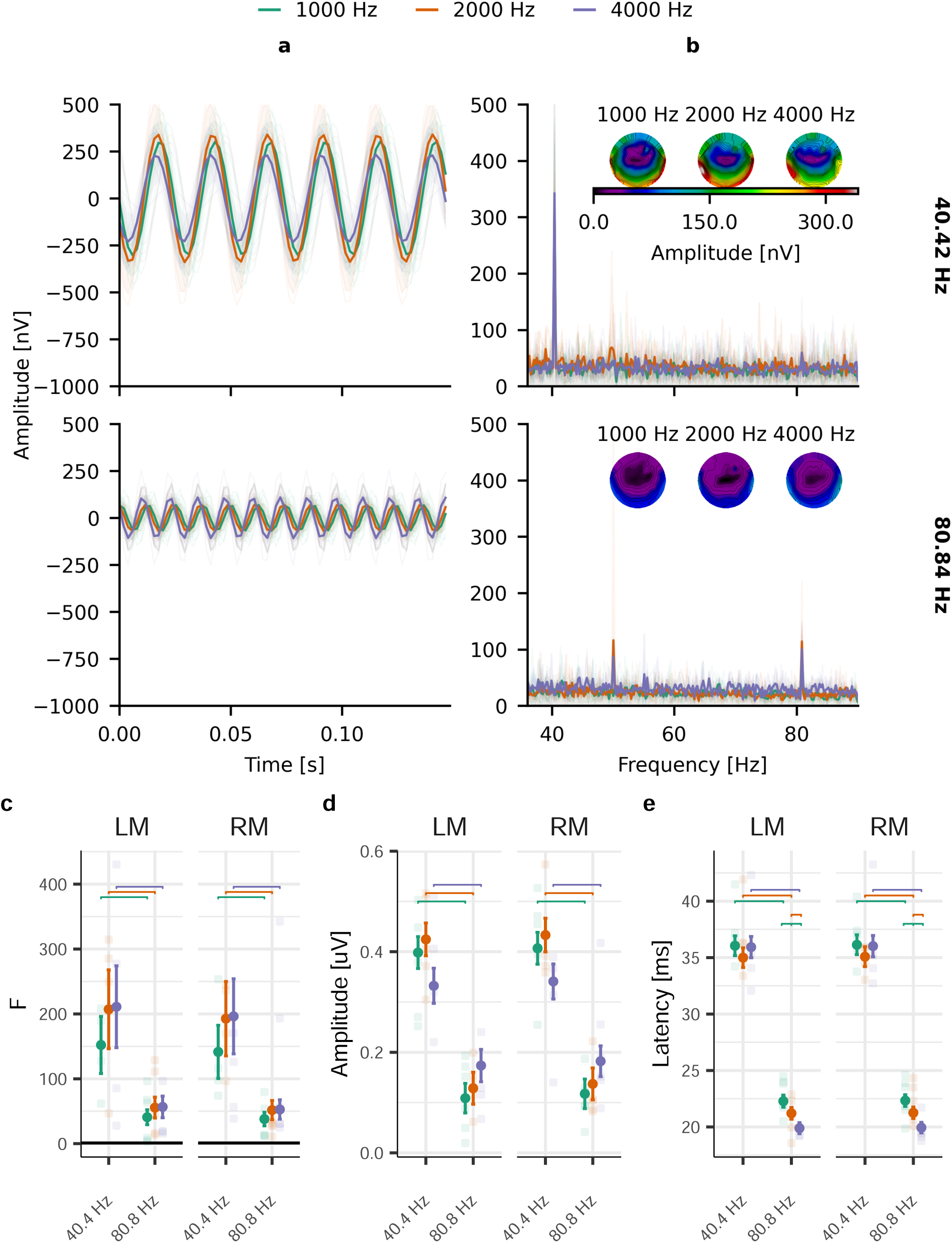
ASSRs for different stimulus bandwidths (upper-cutoff frequencies are indicated by the different colours). **a** Time-domain and **b** frequency-domain responses to 40.42 Hz AM (top) and 80.84 Hz AM (bottom), as labelled on the right. Waveforms (averaged across left and right mastoid channels) are shown for each participant (thin coloured traces) or averaged across all participants (coloured lines). Time-domain traces show the course of the ASSR, bandpass filtered between ±5 Hz of the modulation frequency. The topographic maps within panel **b** show the ASSR amplitude averaged across all participants. F-values, amplitudes, and latencies for left (LM) and right (RM) mastoid channels are shown in panels **c**, **d**, and **e**, respectively. Individual data are shown by semitransparent coloured markers, whilst the mean and standard error of the GLME are shown by the solid coloured markers and error bars. Significant post hoc differences (FDR-corrected) are shown by the horizontal coloured lines.

**Sup. Figure 2.**
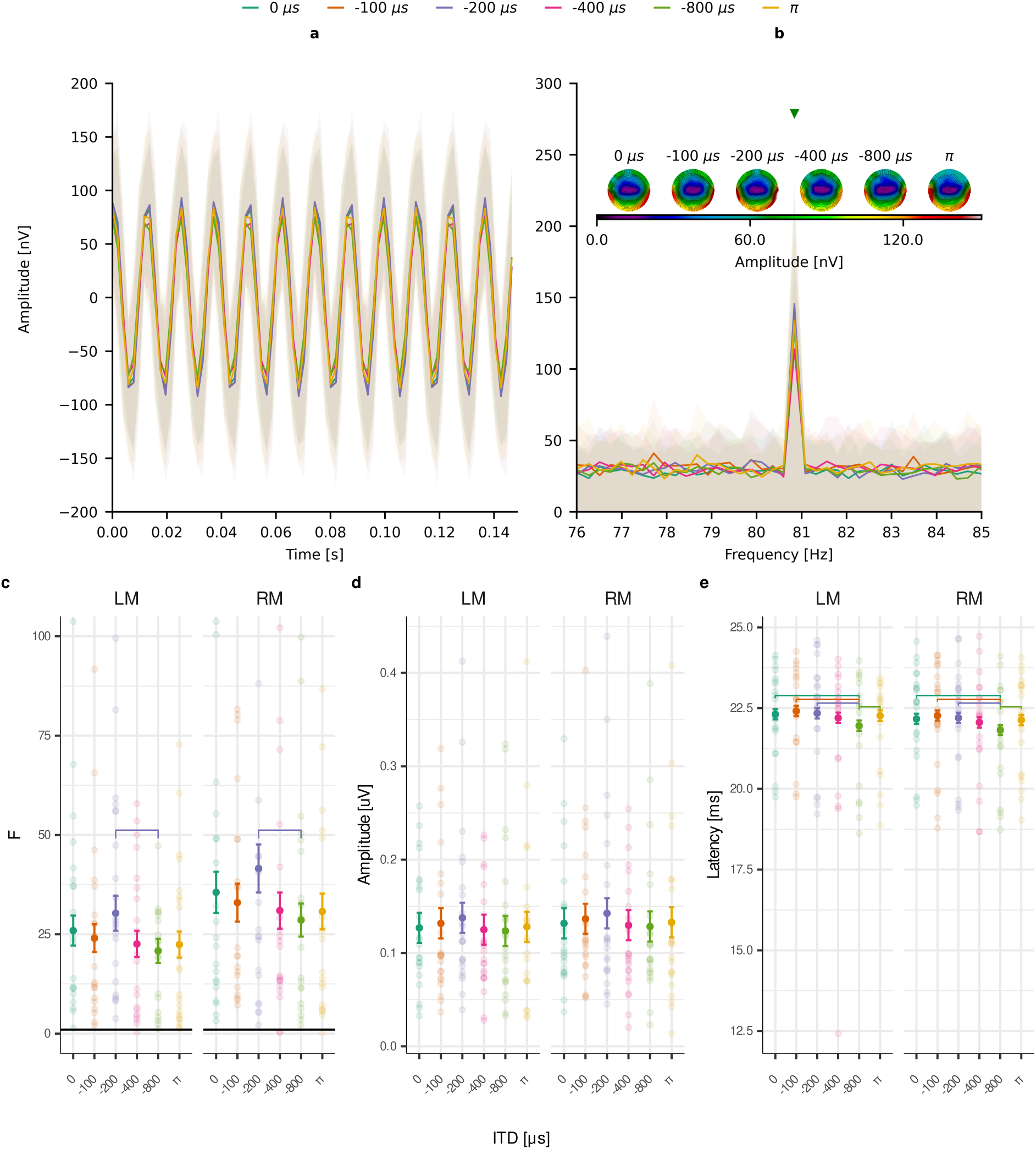
ASSRs for different ITDs. Time- and frequency-domain responses are shown in panels **a** and **b**, respectively, averaged across mastoid recording channels. Time-domain traces show the course of the ASSR filtered between 75.8 and 85.8 Hz. Frequency-domain traces show the ASSR (green marker at 80.84 Hz). Individual traces are shown in grey whilst the group average for each ITD is shown by the coloured lines. ASSR amplitude topographic maps averaged across participants are shown in panel **b**. F-values, amplitudes, and latencies for left (LM) and right (RM) mastoid channels are shown in panels **c**, **d**, and **e**, respectively. Individual data points are shown by semitransparent coloured markers, whilst the mean and standard error of the GLME are shown by the solid coloured markers and error bars, respectively. Significant post hoc differences (FDR-corrected) are shown by the horizontal coloured lines within panels **c**, **d**, and **e**.

## Notes

### Competing Interest Statement

The authors have declared no competing interest.

